# Age-Associated Gut Microbiota and Inflammatory Remodeling in Insulin-Like Growth Factor 1-Deficient Deaf Mice

**DOI:** 10.64898/2026.12.11.773174

**Authors:** Carmen García-Montoya, Judith Beni-Ledesma, Icíar P. López, José M. Zubeldia, Clara Bernet, David Rojas, María Monsalve, José García Pichel, María R. Aburto, Silvia Murillo-Cuesta, Isabel Varela-Nieto

**Affiliations:** Institute of Biomedical Research “Sols-Morreale” (IIBM), CSIC-UAM, Madrid, Spain; Centre for Biomedical Network Research on Rare Diseases (CIBERER), CIBER, ISCIII, Madrid, Spain; Lung Cancer and Respiratory Diseases Unit, Centro de Investigación Biomédica de La Rioja (CIBIR), Fundación Rioja Salud (FRS), Logroño, Spain; Allergy Service, Hospital General Universitario Gregorio Marañón, Madrid, Spain; Gregorio Marañón Health Research Institute (IiGSM), Madrid, Spain; Dept. of Medicine, Complutense University (UCM) School of Medicine, Madrid, Spain; APC Microbiome Ireland, University College Cork, Cork, Ireland; Department of Anatomy and Neuroscience, University College Cork, Cork, Ireland; Hospital La Paz Institute for Health Research (IdiPAZ), 28046 Madrid, Spain

**Keywords:** Aging, ARHL, Gastrointestinal Microbiome, Gut-cochlear axis, IGF-1, Inflammation

## Abstract

Insulin-like growth factor 1 (IGF-1) supports tissue maintenance and auditory function, and its circulating levels decline with age. We investigated whether congenital IGF-1 deficiency is associated with age-dependent alterations in gut microbial ecology and systemic inflammation. Wild-type (WT) and *Igf1*^−/−^ (KO) littermates were studied at 3 and 12 months using auditory brainstem responses, faecal 16S rRNA sequencing, plasma IGF-1 measurements, multiplex protein profiling and RT-qPCR. KO mice exhibited growth restriction, undetectable plasma IGF-1 and early severe auditory dysfunction. Gut microbial community structure differed with genotype and age, with age-associated taxonomic changes including enrichment of *Escherichia* and *Turicibacter* and depletion of *Alistipes* in older KO mice. Plasma inflammatory profiles differed between genotypes, with early interferon-associated and chemotactic changes and broader immune dysregulation at 12 months, including alterations in IL-10 and IL-17A. These findings link congenital IGF-1 deficiency to gut microbial and inflammatory remodeling in a model of severe auditory dysfunction, identifying the microbiota–immune axis as a candidate for investigating age-associated sensory phenotypes under impaired somatotropic signaling.

## Main text

Insulin-like growth factor 1 (IGF-1) coordinates growth, metabolism, neuronal survival and tissue homeostasis. Human *IGF1* defects cause growth failure, neurodevelopmental abnormalities and sensorineural hearing loss (Woods et al., 1996). In mice, complete *Igf1* deletion causes growth restriction, poor survival, hypomyelination and hippocampal neuronal loss (Beck et al., 1995), alongside delayed cochlear maturation, defective innervation, cochlear ganglion neuronal loss and premature stria vascularis degeneration (Camarero et al., 2001; Cediel et al., 2006). These abnormalities are accompanied by premature degenerative changes in the stria vascularis (Riquelme et al., 2010), underlining the reported requirement for IGF-1 for maintenance of the blood-labyrinth barrier integrity with aging (Xu et al., 2026). Circulating IGF-1 declines with age, and impaired signaling has been linked to reduced cellular resilience, chronic inflammation and sensory dysfunction (Werner & Laron, 2023; López-Otín et al., 2023). *Igf1* haploinsufficiency also induces age-associated cochlear inflammation and vulnerability to noise injury (Celaya et al., 2021).

Aging remodels gut microbial ecology and its immune and metabolic outputs (Jang et al., 2024; López-Otín et al., 2023). Murine 16S datasets reveal age-associated changes in alpha diversity, community structure and metabolic potential (You et al., 2022). Microorganisms stimulate host IGF-1 production, whereas altered growth hormone signaling reshapes the gut microbiota (Yan et al., 2016; Jensen et al., 2022). Microbial signals also modulate peripheral cytokine networks and neuroinflammation (O’Riordan et al., 2025). We asked whether complete IGF-1 deficiency is associated with age-dependent microbiota and systemic inflammatory remodeling alongside its established auditory phenotype.

At 3 months, KO mice weighed ≈5-fold less than WT littermates, and this difference expanded at 12 months (≈11-fold). As expected, plasma IGF-1 was undetectable in KO animals (Figure 1A). Auditory brainstem responses (ABR) confirmed early severe auditory dysfunction in KO mice (Camarero et al., 2001; Cediel et al., 2006). Wave I amplitudes were reduced at both ages (Figure 1B), consistent with impaired peripheral auditory neural transmission. Amplitudes appeared further reduced in older KO mice, whereas WT mice developed the expected age-related deterioration (Figure 1B). These findings support an early neuronal phenotype on which metabolic age-associated cochlear changes are superimposed as described (Riquelme et al., 2010).

**Figure 1.**
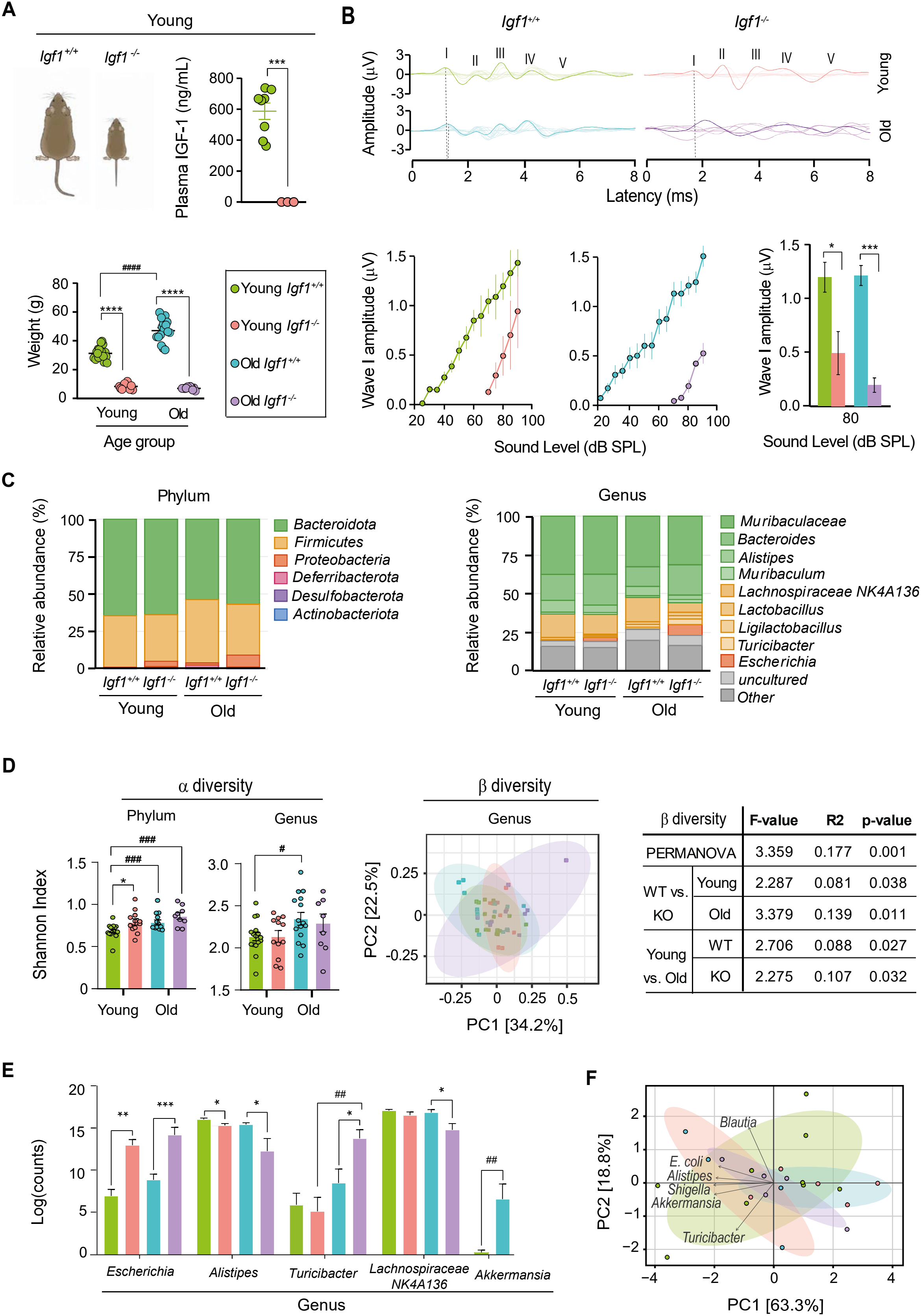
Systemic, auditory and gut microbiota phenotypes of *Igf1*^−/−^ mice at 3 and 12 months. (A) Representative schematic illustrating differences in mouse body size, 3-month plasma IGF-1 levels, and 3- and 12-month differences in body weight between *Igf1*^+/+^ (WT, young: green and old: blue) and *Igf1*^−/−^ (KO, young: red and old: purple). Plasma IGF-1 levels, measured by ELISA were undetectable in KO mice. WT mice displayed age-associated weight gain, whereas KO mice remained below 10 g throughout life. Body weight and plasma IGF-1 levels statistical significances were determined by two-way ANOVA followed by Bonferroni’s post hoc test. Sample size for weight measurements: WT young (*n*=21) and old (*n*=16), KO young (*n*=11) and old (*n*=11); for IGF-1 levels sample size was: WT young (*n*=8) and KO young (*n*=3). Data are presented as mean ± SEM. (B) Representative click-evoked auditory brainstem responses (ABRs) and wave I amplitude–intensity functions (20–90 dB SPL). Bold traces indicate response to maximum sound intensity (90 dB SPL). Young KO mice exhibited markedly elevated ABR thresholds compared with young WT mice, which remained increased in old KO animals. Wave I amplitudes were plotted against stimulus intensity (20-90 dB SPL). KO mice showed reduced wave I amplitudes at both ages, consistent with impaired auditory neural transmission. Data are mean ± SEM. Group comparisons used Student’s t-test after Levene’s test. Sample sizes: WT young (n = 8), WT old (n = 9), KO young (n = 4) and KO old (n = 7). (C) Relative abundance of faecal bacterial phyla and genera at 3 and 12 months. *Firmicutes* increased and *Bacteroidota* decreased with age. *Proteobacteria* were more abundant in KO mice, with *Escherichia* being the predominant genus in this phylum. Less abundant taxa are grouped as “Other”; genus colors correspond to phyla. Sample sizes: WT young (n = 16), WT old (n = 14), KO young (n = 12) and KO old (n = 9). (D) Shannon alpha diversity at phylum and genus levels and genus-level beta-diversity ordination using principal component analysis (PCA) of the faecal microbiota. Alpha diversity was assessed using the Kruskal-Wallis test, beta diversity by PERMANOVA. Shannon index was higher in all groups compared with young WT mice at both taxonomic levels, indicating higher within-sample diversity. Beta diversity analysis revealed differences in microbial community composition across the four study groups, further supporting the contribution of both aging and genotype to alterations in microbiota composition. PERMANOVA results assessing differences in beta diversity between groups are shown in the table. (E) Differentially abundant taxa identified by using linear discriminant analysis Effect Size (LEfSe). Only taxa with p < 0.05 and a LDA score > 4 or < -4 are shown. Data are presented as mean ± SEM. Sample size: WT young (n = 16), WT old (n = 14), KO young (n = 12) and KO old (n = 9). (F) Plasma bacterial DNA analysis by targeted qPCR. Cell free DNA targeted qPCR analysis of bacterial DNA in plasma was carried out. PCA analysis of the tested bacterial genus shaded ellipses indicate the 68% normal-probability region of each group, and arrows show taxon loadings. Patterns for *Escherichia, Blautia, Alistipes, Shigella, Turicibacter* and *Akkermansia* generally paralleled total bacterial DNA. *Blautia* DNA was higher in older KO than age-matched WT mice. In PCA including total bacterial DNA, the first component explained 72.6% of variance. Without total DNA, *Blautia* and *Turicibacter* contributed most strongly to differentiation. PERMANOVA analysis detected no significant genotype (p = 0.33), age (p = 0.096) or interaction (p = 0.99) effects. Sample size: WT young (n = 9), WT old (n = 5), KO young (n = 4) and KO old (n = 5). Statistical significance is indicated as *p* < 0.05: ^*, #^, *p* < 0.01: ^**,##^, *p* < 0.001: ^***,###^, *p* < 0.0001: ^****,####^. Symbols ^*^ and ^#^ indicate comparison between genotypes and ages, respectively.

Faecal 16S rRNA sequencing revealed age- and genotype-associated microbial differences (Figure 1C–E). *Firmicutes* increased and *Bacteroidota* decreased with age in both genotypes. *Proteobacteria* were more abundant in KO mice. Shannon diversity differed among groups, with patterns depending on taxonomic resolution (Figure 1D). Genus-level beta diversity differed across the four groups (PERMANOVA, R^2^ = 0.177, p = 0.001). In older KO mice, differential abundance analysis identified enrichment of *Escherichia* and *Turicibacter* and depletion of *Alistipes* and *Lachnospiraceae NK4A136*, whereas *Akkermansia* increased with age in WT mice (Figure 1E). These taxonomic findings are consistent with the reported complex age-associated remodeling linked to systemic inflammation (You et al., 2022; Jang et al., 2024; Zhang et al., 2026).

Several KO changes paralleled those observed with ageing, suggesting that IGF-1 signaling may contribute to limiting age-associated gut microbiota remodeling. Intestinal dysbiosis and systemic inflammation can negatively impact intestinal permeability barrier function. In turn, increased intestinal permeability can facilitate the infection of virulent bacteria and other microorganisms present in the gut. Thus, to explore circulating microbial DNA presence, we quantified total bacterial DNA and selected taxa in plasma (Figure 1F). Total bacterial DNA tended to be higher in KO mice (p = 0.06) and lower in older mice (p = 0.05). *Blautia* DNA was higher in older KO than age-matched WT mice. Principal component analysis suggested group separation without reaching significance. Detailed taxon-level patterns and ordination results are provided in Figure 1F. These data suggest that *Igf1*-deficient mice harbor a higher plasma bacterial load than WT mice. Circulating bacterial DNA may be relevant to metabolic inflammation (Wang et al., 2025), however, specific bacterial taxa may differ in their ability to translocate into the bloodstream and these results require further investigation. These findings suggest a potentially increased intestinal permeability in old *Igf1*-deficient mice, consistent with the observed dysbiosis and immune profile of these mice.

Plasma proximity-extension profiling revealed an early genotype-associated systemic inflammatory signature that differed at 12 months (Figure 2A–C). Young KO mice showed higher IFN-γ, CCL-22, CCL-11, CXCL-2 and CXCL-11 and lower IL-12, IL-6 and IL-10. Older KO mice exhibited higher IL-17A and CSF-3 and lower IL-10, PD-L2, IFN-λ2 and IL-4 than age-matched WT mice. Within KO mice, age-associated changes included increased IL-17A and decreased IFN-α2, IL-4, CSF-1, IL-10 and PD-L2. WT mice showed reduced IL-22 and increases in PD-L2 and IL-4. These data suggest altered interferon-associated, IL-17A-associated and myeloid-related signaling rather than uniform inflammatory activation. Cochlear inflammatory gene expression also differed by genotype and age, with more limited changes in brain homogenates (Figure 2D). Thus, the expression of several tested cytokines, including IFN-γ, IL-1α, IL-6, and IL-10, increased with age and was partially counteracted in the KO mice cochlea. Except for IL-10, whose role is more complex and context-dependent, these cytokines are generally associated with pro-inflammatory responses.

**Figure 2.**
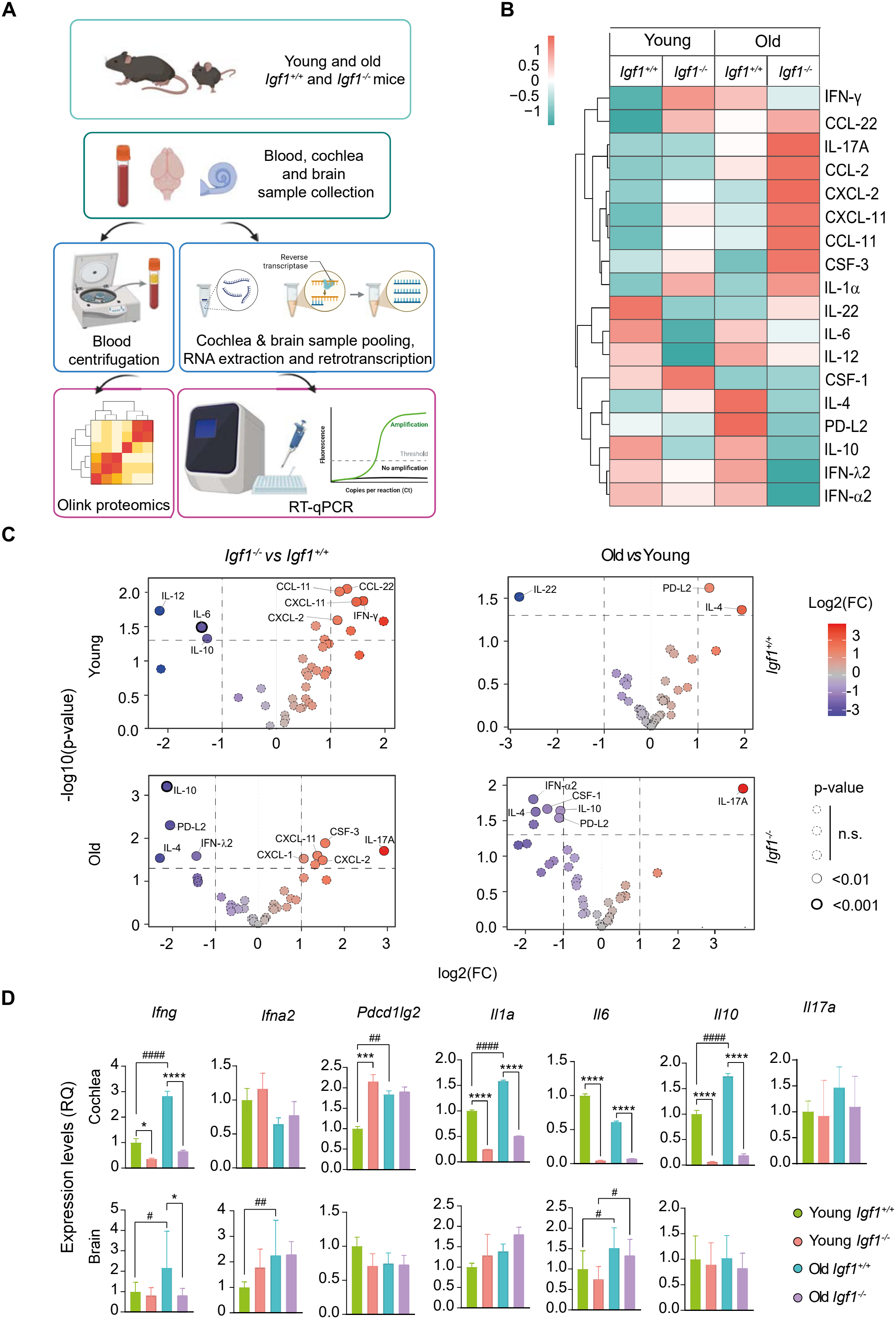
Age- and genotype-associated inflammatory remodeling in *Igf1*^−/−^ mice. (A) Experimental groups and workflow. Plasma proteins were profiled by Olink®, inflammatory transcripts were quantified in cochlea and brain by RT-qPCR. (B) Heatmap showing global overview of Olink® normalized protein expression values in plasma. Data were log-transformed and subsequently z-score normalized. Hierarchical clustering was performed for both proteins and samples using Euclidean distance and the complete-linkage method. (C) Volcano plots of differential plasma protein abundance. Left column: KO versus WT at 3 months (top) and 12 months (bottom). Right column: 12 versus 3 months in WT (top) and KO (bottom). Axes show log2 fold change and −log10 p-value. Differential abundance was assessed by moderated t-tests with empirical Bayes moderation (*limma*). Sample sizes: WT young (n = 9), WT old (n = 8), KO young (n = 5) and KO old (n = 7). (D) Relative gene expression determined by RT-qPCR in pooled cochlear or brain samples (n = 3 pooled samples per group from independent animals), upper and lower rows, respectively. Statistical significance was calculated using 2-way ANOVA followed by Sidak’s multiple comparisons. Data are shown as mean ± SEM. Statistical significance is indicated as *p* < 0.05: ^*,#^, *p* < 0.01: ^**,##^, *p* < 0.001: ^***,###^, *p* < 0.0001: ^****,####^. Symbols ^*^ and ^#^ indicate comparison between genotypes and ages, respectively.

The coexistence of auditory dysfunction, immune remodeling and altered microbial ecology extends previous findings in *Igf1*-haploinsufficient mice, where cochlear inflammation accompanied JNK activation, impaired AKT signaling and noise susceptibility (Celaya et al., 2021). Constitutive IGF-1 deficiency may influence systemic immune regulation from early life, consistent with links between impaired homeostatic resilience and inflammaging (López-Otín et al., 2023), and with the tissue-dependent effects of IGF-1 on ageing and stress responses (Werner & Laron, 2023). Cochlear sensory cells and neurons are particularly vulnerable because of their limited regenerative capacity and dependence on trophic support.

The gut microbiome-immune system-brain framework provides mechanisms by which changes in microbial ecology can modify systemic innate and adaptive immune signaling and thereby influence neural inflammatory responses (O’Riordan et al., 2025). Conversely, the endocrine and metabolic consequences of congenital IGF-1 deficiency may themselves reshape the intestinal environment. Our data identify a coordinated phenotype in which defective somatotropic signaling is accompanied by early neural dysfunction, progressive immune dysregulation and altered gut microbial ecology. Direct assessment of microbial metabolites and blood-barrier function, and microbiota-transfer or inducible IGF-1-deficiency experiments will be needed to establish causality. Nevertheless, these findings place IGF-1 at the intersection of neurotrophic maintenance, immune regulation and gut microbial ecology during aging and provide a mechanistic framework for future studies of age-related sensory decline.

## Experimental procedures

### Mice

MF1/129SvEvTac *Igf1*^+/−^ mice (Liu et al., 1993) were intercrossed to generate *Igf1*^*+/+*^ (WT) and *Igf1*^*−/−*^ (KO) littermates.

### Auditory brainstem responses (ABR)

Hearing was assessed using a Tucker-Davis Technologies (TDT) workstation as previously described (Cediel et al., 2006).

### Faecal DNA extraction and 16S rRNA sequencing

Faecal pellets were collected individually, frozen at −80°C, DNA extracted and the V3–V4 16S rRNA region amplified and sequenced.

### Cochlear and brain dissection and RT-Qpcr

Cochleae and brains were dissected and preserved in RNAlater® and RT-qPCR analyses carried out.

### Plasma analyses

Blood was collected into EDTA tubes. Plasma IGF-1 was quantified by ELISA (Thermo Fisher). Cytokines were measured with the Olink® Target 48 Mouse Cytokine panel (Thermo Fisher). Total DNA was extracted using standard phenol-chloroform/isoamyl procedures and bacterial presence analyzed by qPCR using specific primers.

### Statistics

Detailed information is provided in the Supporting Information.

## Acknowledgements

We thank Marta Canalejo (CIBIR, Logroño), the Genomics Facility (IIB Sols-Morreale) and the Genomics and Bioinformatics Core Facility (CIBIR/Fundación Rioja Salud) for technical support. We thank Elisa Zubeldia-Varela (Facultad de Medicina, USP-CEU) for technical support and advice. The project was supported by MCIN/AEI PID2020-115274RB-I00 and PID2023-147347OB-I00 (to S.M.-C. and I.V.-N.); MCIN/AEI PID2021-127860OB-I00, PID2024-156098OB-I00 and Fundación Rioja Salud (Gobierno de La Rioja, Spain) co-funded by the ERDF (European Regional Development Fund)/ESF (European Social Fund) FEDER011_2024/ID-1813 (to J.G.P.); MCIN/AEI PID2024-159721OB-I00 and by the EU Horizon Europe Program under the EIC Pathfinder grant DiBaN GA-101162517 (to M.M.). C.G.-M. holds a MCIN contract PRE2021-101114 and J.B.-L. a predoctoral fellowship PRDLR258489BENI from the Scientific Foundation of the Spanish Association Against Cancer (AECC). M.R.A. was supported by European Research Council (ERC) Starting Grant (RADIOGUT; Grant Agreement No. 101040951) and by a Science Foundation Ireland/Irish Research Council (SFI/IRC) Pathway Award (21/PATH-S/9424).

## Author contributions

CGM: Formal analysis; Investigation; Resources; Data curation; Writing – original draft.

JBL: Formal analysis; Investigation; Resources; Data curation; Writing – review & editing.

IPL: Methodology; Formal analysis; Investigation; Resources; Data curation; Writing – review & editing: Supervision.

JMZ: Formal analysis; Investigation; Resources; Data curation; Writing – review & editing. DRR: Formal analysis; Investigation; Resources; Data curation; Writing – review & editing.

CBG-S: Formal analysis; Investigation; Resources; Data curation; Writing – review & editing.

MM: Conceptualization; Methodology; Formal analysis; Resources; Data curation; Writing – review & editing; Supervision; Funding acquisition.

JGP: Conceptualization; Methodology; Formal analysis; Resources; Data curation; Writing – review & editing; Supervision; Funding acquisition.

MRA: Conceptualization; Methodology; Data curation; Writing – review & editing; Visualization; Supervision; Funding acquisition.

SMC: Conceptualization; Methodology; Formal analysis; Investigation; Resources; Data curation; Writing – review & editing; Supervision; Funding acquisition.

IVN: Conceptualization; Methodology; Formal analysis; Data curation; Writing – original draft; Visualization; Supervision; Funding acquisition.

## Data availability

Raw 16S rRNA sequence data are deposited on the SRA repository, with accession number: PRJNA1536317. Processed microbiome data, Olink® outputs, source data underlying the figures and analysis are deposited on DIGITAL.CSIC (DOI: 10.20350/digitalCSIC/29153).

## SUPPORTING INFORMATION

### Mice

MF1/129SvEvTac *Igf1*^*+/−*^ mice (Liu et al., 1993) were intercrossed to generate *Igf1*^*+/+*^ (WT) and *Igf1*^*−/−*^ (KO) littermates. Animals were studied at 3 and 12 months of age because survival of *Igf1*^*−/−*^ mice is limited. Both males and females were included in all experimental groups, which were balanced across genotypes whenever possible. Given the impaired sexual development and infertility observed in *Igf1*^*−/−*^ mice, analyses were performed without stratification by sex. Mice were maintained under standard conditions in cages with bedding and nesting material, 12 h light/dark cycle, controlled temperature and humidity, and *ad libitum* access to irradiated food and water. All procedures were approved by the CSIC ethics committee and Comunidad de Madrid (PROEX 325.4/21 and 062.6/25) in accordance with applicable European and national legislation.

### Auditory brainstem responses (ABR)

Hearing was assessed using a Tucker-Davis Technologies (TDT) workstation as previously described (Cediel et al., 2006). Briefly, click and tone-burst stimuli (4, 8, 16, 24 and 32 kHz) were presented with an MF1 magnetic speaker (TDT) from 90 to 20 dB SPL in 5–10 dB SPL steps. Click stimuli were 0.1 ms, and tone-burst stimuli were 5 ms in duration (2.5 ms each for rise and decay, without plateau). The thresholds of click-evoked and tone-evoked ABRs, peak latencies and amplitudes were determined. Data analysis was performed with BioSigRP TM software (TDT). The slope of the linear regression between Wave I amplitude and stimulus intensity was quantified as reported (Johannesen et al., 2019).

### Faecal DNA extraction and 16S rRNA sequencing

Faecal pellets were collected individually, frozen at −80°C and DNA was extracted with the DNeasy Blood & Tissue Kit (Qiagen). The V3–V4 16S rRNA region was amplified and sequenced on an Illumina MiSeq (2 × 300 bp). Reads were processed in QIIME 2 (Bolyen et al., 2019) with DADA2 and taxonomy was assigned against SILVA. Alpha diversity was quantified with the Shannon index; beta diversity PCA was calculated by Bray-Curtis distances.

### Cochlear and brain dissection and RT-Qpcr

Following euthanasia, cochleae and brains were dissected and preserved in RNAlater®. RNA extraction (n=3 pooled samples/group), cDNA synthesis and RT-qPCR analyses (Applied Biosystems 7900HT) were performed as described (Celaya et al., 2021). Relative expression levels were determined using the 2^−ΔΔCt^ method with *Hprt* as the reference gene.

### Plasma analyses

Blood was collected into EDTA tubes. Plasma IGF-1 was quantified by ELISA (Thermo Fisher). Cytokines were measured with the Olink® Target 48 Mouse Cytokine panel (Thermo Fisher). Total DNA was extracted using standard phenol-chloroform/isoamyl procedures, 500 ng of phage λ DNA was added to plasma samples to verify extraction yield. DNA was quantified using a NanoDrop spectrophotometer (Thermo Fisher Scientific) and analyzed by qPCR using the specific primers listed below. 10 ng of DNA per reaction were amplified using the QuantiFast SYBR Green PCR Kit (Qiagen GmbH). Samples were run in triplicates in a Mastercycler RealPlex2 (Eppendorf). The relative concentration of each DNA was estimated as -ΔΔCt and calculated as [(Ct for the target DNA - Ct for the loading control) - mean Ct for the group of samples].

Primer list:

*Phage λ*

Fw 5’-GATGGACTTTGGCCAGACC-3’

Rv 5’-TAACACGCTCACCATGAAGC-3’

*Alistipes*

Fw 5’-TCTGACGTTGAGGCACGAAA-3’

Rv 5’-TCGAGATTCGCATCCCATCG-3’

*Shigella*

Fw 5’-TCTGAGAGGATGACCAGCCA-3’

Rv 5’-GTTTACGGCGTGGACTACCA-3’

*Escherichia*

Fw 5’-CATTGACGTTACCCGCAGAAGAAGC-3’ CTCTACGAGACTCAAGCTTGC-3’

*Turicibacter*

Fw 5’-CCACACTGGGACTGAGACAC-3’

Rv 5’-TTCAGCACTGAGGTTCGACC-3’

*Blautia*

Fw 5’-GCCACATTGGGACTGAGACA-3’

Rv 5’-TTCTTGCGAACGTACTCCCC-3’

*Akkermansia*

Fw 5’-GGCGGGTTCCTGGACATTAA-3’

Rv 5’-CCCCTCTGTACTGGGCATTG-3’

Universal 16S bacterial primers

Fw 5’-TCCTACGGGAGGCAGCAGT-3’

Rv 5’-GGACTACCAGGGTATCTATCCTGTT-3’

### Statistical analyses

Analysis of general phenotyping was carried out by using GraphPad Prism version 8.0.1 and SPSS v21.0 software. Body weight and plasma IGF-1 levels were analyzed by two-way ANOVA followed by Bonferroni’s multiple-comparisons test. ABR thresholds were compared between groups using Student’s t-test. Olink® analysis was performed using MetaboAnalyst 6.0.1 and R (version 4.5). For differential protein expression analysis, moderated t-tests with empirical Bayes moderation (limma) (Ritchie et al., 2015) were performed, and differential expression was quantified using log2 fold change (log2FC). Data were obtained as log2-transformed and z-score normalized for heatmap representation. Microbiota analysis was carried out by using Microbiome Analyst 3.0 and R (version 4.5). Alpha diversity was analyzed using the Kruskal-Wallis test followed by pairwise comparisons, whereas beta diversity was assessed by PERMANOVA with pairwise comparisons. Differentially abundant taxa were identified using LEfSe, applying an LDA score threshold of >4 or <−4 and a significance cutoff of p < 0.05. Data are presented as mean ± SEM.

Evaluation of the presence of bacterial taxa in serum was carried as follows: ImageJ was used for image analysis. Quantitative data were incorporated into Excel spreadsheets. PCA was performed on mean-centered and unit-variance-scaled qPCR relative abundances of six bacterial taxa. Values below the detection limit were set to one unit below the lowest detected value for each taxon. Gene expression data were analyzed by two-way ANOVA followed by Sidak’s multiple-comparisons test. Differences between groups were tested by PERMANOVA with genotype, age and their interaction as factors. Analyses were performed in R version 4.4.1 (R Core Team, 2024) using the vegan (v2.7.3) and ggplot2 (v3.5.2) packages.

Statistical significance was set at p < 0.05 for all analyses. Statistical significance is indicated as *p* < 0.05: ^*,#^, *p* < 0.01: ^**,##^, *p* < 0.001: ^***,###^, *p* < 0.0001: ^****,####^. Symbols ^*^ and ^#^ indicate comparison between genotypes and ages, respectively.

